# Sex Differences in Early Face Encoding Vary Between Adolescents and Adults

**DOI:** 10.64898/2026.12.02.770382

**Authors:** Guilai Zhan, Lingzhi He, Chunhua Fei, Liangkai Sun, Ziru Cui, Yi Xu, Jinmei Qin, Zhipeng Cao

## Abstract

Early face processing may be particularly important during adolescence, when peer relationships become increasingly salient. However, findings on differences between adolescents and adults in early face encoding remain inconsistent. Whether sex differences in this process vary between these age groups is also unclear. In the present study, we examined ERP and time-frequency responses during an emotional dot-probe task in 150 participants, including 99 adolescents aged 11–19 years and 51 adults aged 20–31 years. We found that adults showed more negative N170 amplitudes and stronger theta-band power within the N170 time window at posterior temporal electrodes than adolescents. Notably, the effect of sex varied by age group. Adult females showed more negative N170 amplitudes and shorter N170 peak latencies than males, whereas no reliable sex differences were observed in adolescents. These findings suggest that early face encoding continues to develop from adolescence into adulthood and that sex-related differences in early face processing may become more apparent in adulthood.

## Introduction

Adolescence is a critical developmental period characterized by rapid physical, cognitive, affective, and psychosocial changes (Steinberg & Morris, 2001). During this period, adolescents’ social lives shift from predominantly family-centered interactions toward increasingly complex relationships with peers (Brown & Larson, 2009; Nelson et al., 2005). Social reorientation theory suggest that this transition is associated with heightened sensitivity to socially relevant cues and ongoing maturation of neural systems supporting social cognition (Blakemore, 2008; Blakemore & Mills, 2014; Cheng et al., 2024; Nelson et al., 2005). Faces provide a rich source of socially relevant information, including cues to identity, emotional state, attentional focus, and communicative intent (Frith, 2009; Haxby et al., 2000). The ability to rapidly extract this information from faces is an important aspect of social cognition and may be particularly relevant during adolescence, when peer relationships become increasingly salient.

Functional magnetic resonance imaging (fMRI) studies have identified a distributed network for face perception, with core regions in the inferior occipital cortex, fusiform gyrus, and posterior superior temporal sulcus (Haxby et al., 2000). A meta-analysis of 105 fMRI studies further implicated the amygdala, insula, and prefrontal regions in emotional-face processing (Fusar-Poli et al., 2009). However, adolescents do not consistently show stronger neural responses to emotional faces than adults. A review of adolescent emotion processing found that some studies reported greater amygdala responses in adolescents, whereas several reported lower fusiform activation (Del Piero et al., 2016). Although fMRI can localize activity associated with emotional face processing, its limited temporal resolution makes it difficult to resolve early face-sensitive responses within the first 200 ms after stimulus onset (Bentin et al., 1996; Logothetis, 2008).

Electroencephalography (EEG), with its millisecond temporal resolution, is well suited to examining early neural responses during face encoding (Rossion, 2014). The N170 is a negative-going ERP component over occipitotemporal sites that typically peaks around 170 ms after face onset. Bentin et al. (1996) showed that faces elicited a pronounced N170 compared with nonface stimuli, and subsequent research linked this component to structural encoding of faces (Eimer, 2000). Its amplitude and peak latency have been widely used to investigate early face perception and its development (Rossion, 2014; Taylor et al., 2004). Direct comparisons of adolescents and adults have yielded differing N170 amplitude findings. Grose-Fifer et al. (2020) reported larger N170 amplitudes in adolescents than in adults, with the largest age effect for stimuli with low spatial frequencies. By contrast, Liu et al. (2016) found less negative N170 amplitudes and longer peak latencies in adolescents during an emotional oddball task. Although age-related differences have been examined, previous findings do not yet provide a consistent finding regarding differences between adolescents and adults in early face encoding.

Sex differences in face processing raise a further developmental question. Meta-analytic evidence indicates a small female advantage in decoding affective cues (Hall et al., 2025), and a large behavioral study found faster and more sensitive discrimination of blended facial emotions in adolescent girls than in boys (Lee et al., 2013). However, a systematic review reported minimal overall sex differences in adolescent emotion recognition (Zupan & Eskritt, 2024). Behavioral performance alone does not establish whether sex differences are already present during early neural face encoding. In adults, Nowparast Rostami et al. (2020) reported more negative N170 amplitudes and shorter peak latencies in women than in men during neutral-face processing. In a pooled analysis of data from children, adolescents, and adults, Taylor et al. (2004) found shorter N170 latencies to neutral faces in females than in males. There was no significant interaction between sex and age, and this latency difference was not consistently observed in the individual studies. It is still unclear that whether sex differences in N170 amplitude and peak latency vary between these age groups during face processing.

To address these questions, we examined how early face encoding differed between adolescents and adults and whether sex differences in this process varied between the two age groups. The present study included 150 participants (99 adolescents and 51 adults) who completed an emotional dot-probe task in which participants indicated the location of a target that appeared after a face pair, while brain activities were recorded using EEG. We focused on neural responses during the cue phase, especially the N170 component amplitude and peak latency alongside theta-band power within the N170 time window. Then, we compared these measures between adolescents and adults and examined sex differences within each age group. To complement these early measures, we also examined P3 responses in supplementary analyses. Given the inconsistent N170 findings in previous comparisons between adolescents and adults (Grose-Fifer et al., 2020; Liu et al., 2016), we examined differences between age groups without making a directional hypothesis. For sex differences, adult findings from neutral-face processing (Nowparast Rostami et al., 2020) provided a basis for expecting more negative N170 amplitudes and shorter peak latencies in adult females than in adult males. We further examined whether this pattern would also be evident in adolescents.

## Materials and Methods

### Participants

A total of 168 participants were recruited for the study: 108 adolescents from a local school and 60 adults through online advertisements. Participants completed a broader assessment battery that included resting-state recordings, a monetary incentive delay (MID) task, a stop-signal task (SST), an emotional dot-probe task, and a naturalistic movie-viewing paradigm involving two movie clips. The battery also included questionnaires and additional behavioral tasks. The present study focused on data from the emotional dot-probe task. Adolescent participants completed the Chinese self-report Pubertal Development Scale (PDS; Chan et al., 2010; Ou, 2015), which assess the degree to which several indicators of puberty. The PDS consists of three common items (height, body hair, skin changes) and two specified-sex items. Boys were asked about facial hair growth and voice deepening, whereas girls were asked about breast development and menarche. Items were rated on a 5-point scale (0 = unclear, 1 = no development, 4 = seem completed development), with menarche recoded as 1 (no) or 4 (yes). Before participation, written informed consent was obtained from participants of legal age (≥18 years old). For minors, informed assent was obtained from the participants themselves, and informed consent was also obtained from their parents or legal guardians. This study was approved by the Ethics Committee of Shanghai Xuhui Mental Health Centre (2024KY023).

### Emotional dot-probe task

The stimulus set comprised 90 grayscale face images, balanced across three expression categories (positive, neutral, and negative) and two face-sex categories (female and male), with 15 images in each combination. Facial stimuli were drawn from the Chinese Facial Affective Picture System (CFAPS; Gong et al., 2011), whose photographs were processed to remove external facial features and standardized in grayscale, brightness, contrast, and size. For each combination of expression and face sex, the first 15 images in ascending order of image number meeting recognition agreement >85% and expression intensity ≥5 on a 9-point scale were retained, yielding 90 images comprising 30 happy, 30 sad, and 30 neutral faces, with equal numbers of female and male faces. Mean recognition agreement was 98.55%, 92.14%, and 91.20%, and mean expression intensity was 5.86, 5.97, and 5.75 for happy, sad, and neutral faces, respectively.

On each trial, two same-sex faces were presented side by side as a positive–neutral, negative–neutral, or neutral–neutral pair. Neutral–neutral pairs served as the baseline condition, whereas emotional–neutral pairs placed the emotional face equally often on the left and right. Images were drawn pseudorandomly without replacement from each pool defined by expression and face sex, which was reshuffled once all images in that pool had been used. As shown in **Figure 1**, each trial began with a white fixation cross displayed for 800–1000 ms, followed by the presentation of a face pair for 500 ms. Then, the fixation cross was presented for 400–600 ms. A white circular target then appeared on the left or right, remaining on screen until response or for a maximum of 1000 ms. Participants were instructed to indicate the dot’s location as quickly and accurately as possible. They pressed F with their left index finger for left targets and J with their right index finger for right targets.

**Figure 1.**
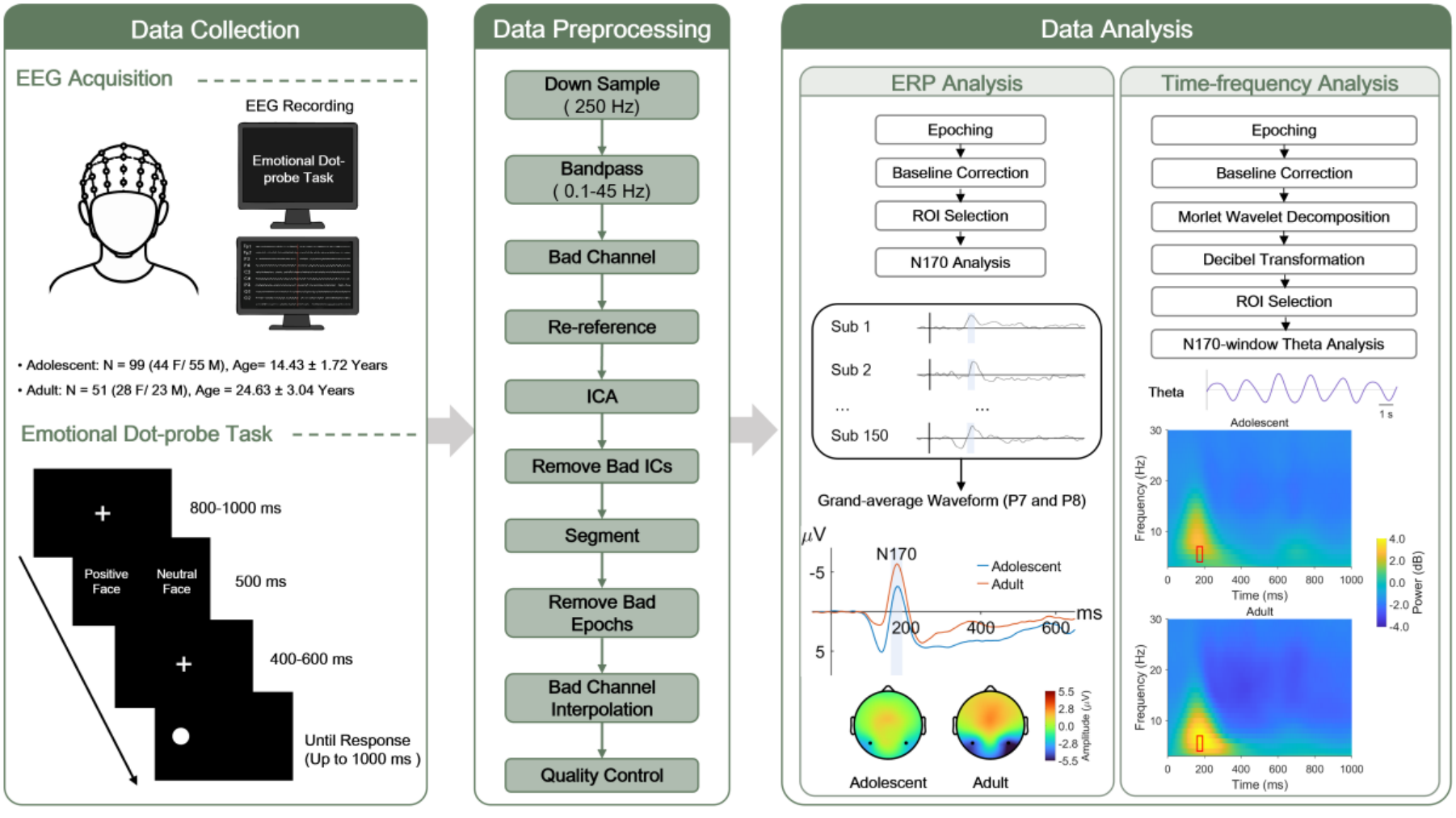
Overview of the experimental procedure, data preprocessing and data analysis. Adolescents (N = 99) and adults (N = 51) performed an emotional dot-probe task while EEG signals were recorded. EEG data were preprocessed and analyzed using ERP and time-frequency methods, focusing on the N170 amplitudes, N170 latencies and theta (4–7 Hz) activity within the N170 time window. Emotional dot-probe task: Trial sequence of the emotional dot-probe task. Each trial began with a central fixation cross (800–1000 ms) in the screen, followed by a pair of same-gender face cues (500 ms). After face disappeared, the fixation cross remained visible during a variable 400–600 ms cue–target interval. A white circular target then appeared on the left or right side of the screen lasting for 1000 ms and disappeared immediately after a valid response. Participants were instructed to press ‘F’ for a left target and ‘J’ for a right target. Face pairs were positive–neutral, negative–neutral, or neutral–neutral; face gender, emotional-face location, and target location were balanced. Text labels represent the face stimuli in the task schematic.

The task comprised three blocks of 60 trials, for a total of 180 trials. The design combined five left–right face arrangements (positive–neutral, neutral–positive, negative–neutral, neutral–negative, and neutral–neutral), two face-sex categories, and two target locations, yielding 20 conditions. Each condition was presented three times per block and nine times overall, with trials arranged in pseudorandom order. Collapsing across left–right arrangements yielded 72 positive–neutral, 72 negative–neutral, and 36 neutral–neutral trials. Face sex and target location were balanced, with 90 trials each for female and male faces and 90 each for left and right targets. Of the 144 emotional–neutral trials, 72 were congruent, with the target appearing on the same side as the emotional face, and 72 were incongruent, with the target appearing on the opposite side. Participants received text and audio instructions before the task. Before the main emotional dot-probe task, participants completed 20 practice trials to familiarize themselves with the procedure and response mappings. Visual feedback on response accuracy was displayed for 1000 ms after each practice trial. For the main task, each block began with a 3-s countdown and ended with accuracy feedback and a self-paced break.

The task was implemented in PsychoPy (version 2023.2.1) through PsyFlow (version 0.3.0). Stimuli were displayed full-screen against a black background at a resolution of 2560 × 1600 pixels. The monitor was 34.5 cm wide, and participants were positioned approximately 60 cm from the screen. Each face subtended 4.5° × 5° of visual angle and was centered 4.5° to the left or right of screen center. The circular target had a radius of 1° and was centered 4° to the left or right of screen center.

### EEG recording and preprocessing

EEG data were collected by a wireless EEG acquisition system (Neuracle Technology, Shanghai, China). The system consists of a 64-channel cap. Electrodes were positioned according to the 10/20 international system. The EEG signal was sampled at 1000 Hz with Cz as the reference, and electrode impedance was maintained below 15 kΩ. During the recording, participants were seated comfortably and instructed to remain relaxed while minimizing blinking and eye movements.

EEG data were preprocessed in MATLAB using EEGLAB (version 2023.1; Delorme & Makeig, 2004) and the FASTER toolbox (Nolan et al., 2010). The continuous recordings comprised 59 scalp EEG channels, four electrooculographic (EOG) channels (HEOR, HEOL, VEOU, and VEOL), and one electrocardiographic (ECG) channel. Data were downsampled from 1,000 to 250 Hz and band-pass filtered between 0.1 and 45 Hz. Power-line noise at 50 Hz was attenuated using CleanLine plugin (version 2.0; Mullen, 2012). EEG channels exhibiting excessive noise were identified using the CleanRawData plugin. Channel were classified as bad when they showed a flatline lasting for at least 5 s, a correlation with the remaining channels below .08, excessive line noise, or poor signal quality affecting more than 50% of the recording. The flagged channels were temporarily excluded, and the remaining data were re-referenced to their average. Independent component analysis (ICA) was then applied to detect and remove non-neural artifacts. To improve the stability of the decomposition, a copy of the data high-pass filtered at 1 Hz was used to ICA estimation. The resulting component weights were applied to the original 0.1–45 Hz data. Artifactual components were classified by a combination of ICLabel, FASTER, and correlations with ECG signal. Components assigned a probability of more than .70 for muscle, ocular, cardiac, line-noise, or channel-nose activity using ICLabel (Pion-Tonachini et al., 2019) were flagged for rejection. Components flagged as abnormal by FASTER or showing an absolute correlation greater than .4 with the ECG signal were also marked for rejection, provided that ICLabel assigned them a brain-activity probability of no more than .70. The ECG channel was processed separately for the identification of cardiac artifacts. Identified components were removed, and then excluded channels during earlier preprocessing were then reconstructed using spherical interpolation.

For the Emotion Dot task, the continuous data were epoched separately time-locked to cue onset and target onset. Each epoch included a time window from 1,000 ms before to 2,000 ms after each event onset. Bad epochs were identified using a combination of automated probability-based rejection procedure and FASTER. During each iteration of the probability-based rejection procedure, the maximum proportion was set to 2%. Using a threshold of three standard deviations, FASTER flagged epochs with abnormal mean activity, variance, or amplitude range. Epochs identified by either procedure were removed. For the remaining epochs, bad channels were detected separately within each epoch using FASTER. Spherical-spline interpolation was applied to reconstructed abnormal channels. The four EOG channels were excluded from the epoch-wise channel detection and removed after interpolation. This resulted in 59 scalp EEG channels for subsequent analyses. Following automated preprocessing, all preprocessed datasets were visually inspected using ManualQC (Xu et al., 2026; https://github.com/zh1peng/ManualQC) to assess data quality and identify residual artifacts including potential bad channels, epochs and components.

## Data analysis

Behavioral responses were analyzed for correct trials with reaction times between 200 and 1,200 ms after target onset (Xiao et al., 2022), and participants with an overall accuracy below 85% were excluded. Attentional bias scores were calculated as reaction time on incongruent trials minus reaction time on congruent trials (Evans & Britton, 2018). Positive scores indicate that participants showed an attentional bias toward emotional faces. Attentional bias scores were tested against zero using one-sample t tests.

EEG data were epoched from −200 to 1,000 ms relative to face stimulus onset, with the −200 to 0 ms prestimulus interval used for baseline correction. The N170 component was measured as the mean amplitude within the 160–190 ms time window (Lin & Liang, 2025), averaged across electrodes P7 and P8. N170 peak latency was also extracted from the same time window. As a supplementary analysis, mean amplitude was examined within the P3 time window of 350–530 ms (Zhan et al., 2025) at electrodes P7 and P8. As the N170 scalp topographies showed a potential difference in frontocentral regions, we performed a supplementary analysis of N170 amplitude over the frontocentral regions (Fz, F1, F2, FCz, FC1, FC2, Cz, C1 and C2).

For time-frequency analysis, data were segmented from -1,000 to 1,500 ms relative to face onset, with baseline correction performed using the -200 ms to 0 ms prestimulus interval. Time–frequency decomposition was performed in MATLAB by convolving the EEG data with complex Morlet wavelets using a custom implementation. The number of wavelet cycles increased linearly with frequency, from 3 cycles at 3 Hz to 10 cycles at 40 Hz. Time-frequency power was normalized relative to the −200 to 0 ms prestimulus baseline using a decibel (dB) transformation, calculated as 10 × log10(power/baseline mean power). The primary time-frequency analysis focused on theta-band power (4–7 Hz) within the N170 time window (160–190 ms). Supplementary analyses examined theta-(4–7 Hz), alpha-(8–12 Hz), and beta-band (13–30 Hz) power within the P3 time window (350–530 ms), with detailed results reported in the Supplementary Results. Both time windows matched those used in the ERP analysis.

Analyses were conducted in MATLAB R2024b. Reaction time, ERP, and time-frequency measures were analyzed using mixed repeated-measures ANOVA. Age group (adolescent, adult) was modeled as a between-subjects factor. Valence (positive, negative, neutral) was measured as within-subject factors in separate analyses. To examine sex dffierence, additional models included participant sex (female, male) as a between-subjects factor. Greenhouse-Geisser correction was applied when sphericity assumptions were violated. For both EEG and behavior data, Bonferroni correction was applied to post hoc pairwise comparisons following significant main effect involving more than two levels and to post hoc pairwise comparisons in follow-up simple effects analyses when significant interaction effects were found. In Bonferroni correction, the coefficients were set to the number of comparisons in post hoc pairwise comparison of interaction effects or main effects. Bonferroni correction was separately applied to three N170-window EEG outcomes because they suggested different and complementary aspects of neural face processing. The significance level was set at α = .05.

To explore whether sex-related differences in early face processing varied with pubertal development within the adolescent group, we fitted separate multiple linear regression models for N170 amplitude and theta-band power within the N170 time window. PDS scores were averaged across the available items (van Rijn et al., 2023). Each model included age, sex, PDS mean score, and the sex × PDS interaction. Age and PDS mean scores were mean-centered before constructing the interaction terms, and sex was coded as 0 for males and 1 for females. N170 amplitude and theta-band power were calculated by averaging across three valence conditions, as sex × valence interactions were nonsignificant in adolescents. Sensitivity analyses additionally included the age × sex interaction to allow the association between age and each neural outcome to differ by sex. Unstandardized regression coefficients (β) and 95% confidence intervals are reported.

## Results

### Behavioral performance and attentional bias

Following standard EEG preprocessing and quality control procedures, 9 adolescents and 8 adults were excluded. Additionally, one adult participant was excluded from further analysis because behavioral data were unavailable. The final analysis included 150 participants, comprising 99 adolescents and 51 adults. The adolescent group included 44 females (mean age =14.11, *SD* = 1.37) and 55 (mean age = 14.69, *SD* = 1.92) males aged 11-19 years (mean age = 14.43 years, *SD* = 1.72). The adult group included 28 females (mean age = 24.54, *SD* = 3.02) and 23 males (mean age = 24.74, *SD* = 3.12) aged 20-31 years (mean age = 24.63 years, *SD* = 3.04). After screening for response time and accuracy, 4.95% of trials were removed, and no participant was excluded due to accuracy below 85%.

Adolescents responded faster to the probe than adults (*F*(1, 148) = 5.37, *p* = .022, *η*_*p*_^*2*^ = .04). Reaction time also varied by emotional valence (*F*(2, 296) = 9.23, *p* < .001, *η*_*p*_^*2*^ = .06). Compared with the neutral condition, responses were faster in both the positive condition (*t*(149) = 3.11, *p* = .007, Cohen’s *d* = 0.25) and the negative condition (*t*(149) = 3.34, *p* = .003, Cohen’s *d* = .27). Including participant sex did not reveal a main effect of sex on reaction time (*F*(1, 146) = 0.14, *p* = .706, *η*_*p*_^*2*^ < .01). In the negative condition, positive attentional bias scores were observed in both adolescents (*t*(98) = 3.06, *p* = .003, Cohen’s *d* = .31) and adults (*t*(50) = 3.07, *p* = .003, Cohen’s *d* = .43). The magnitude of bias toward negative faces did not differ reliably between age groups (*t*(148) = .24, *p* = .810, Cohen’s *d* = .04). Behavioral descriptive statistics are presented in **Table 2**. In behavioral analyses stratified by sex, significant bias toward negative faces was observed in both adolescent females (*t*(43) = 3.19, *p* = .003, Cohen’s *d* = .48) and adult females (*t*(27) = 2.37, *p* = .025, Cohen’s *d* = .45). Bias toward negative faces did not differ significantly between these female subsamples (*t*(70) = 0.24, *p* = .812, Cohen’s *d* = .06).

### Age-group differences in ERP and time-frequency responses

As shown in **Figure 2**, adults showed more negative N170 amplitudes than adolescents (*F*(1, 148) = 26.78, *p* < .001, *η*_*p*_^*2*^ = .15). Emotional valence also modulated N170 amplitude (*F*(2, 296) = 4.47, *p* = .014, *η*_*p*_^*2*^ = .03). Compared with the negative condition, both the positive condition (*t*(149) = 3.65, *p* = .001, Cohen’s *d* = .30) and the neutral condition (*t*(149) = 2.64, *p* = .028, Cohen’s *d* = .22) elicited more negative N170 responses. Theta-band power within the N170 time window was also greater in adults than in adolescents (*F*(1, 148) = 31.81, *p* < .001, *η*_*p*_^*2*^ = .18). The effect of emotional valence was not significant (*F*(2, 296) = 2.86, *p* = .059, *η*_*p*_^*2*^ = .02). Supplementary analyses of frontocentral mean amplitude within the N170 time window showed more positive amplitudes in adults than in adolescents (**Figure S1**). Supplementary analyses of the P3 window at P7 and P8 showed greater posterior positivity in adolescents than in adults. No reliable theta effects were observed in the P3 window. In the same time window, adults showed lower baseline-relative alpha- and beta-band power (more negative dB values) than adolescents (**Figure S3**).

**Figure 2.**
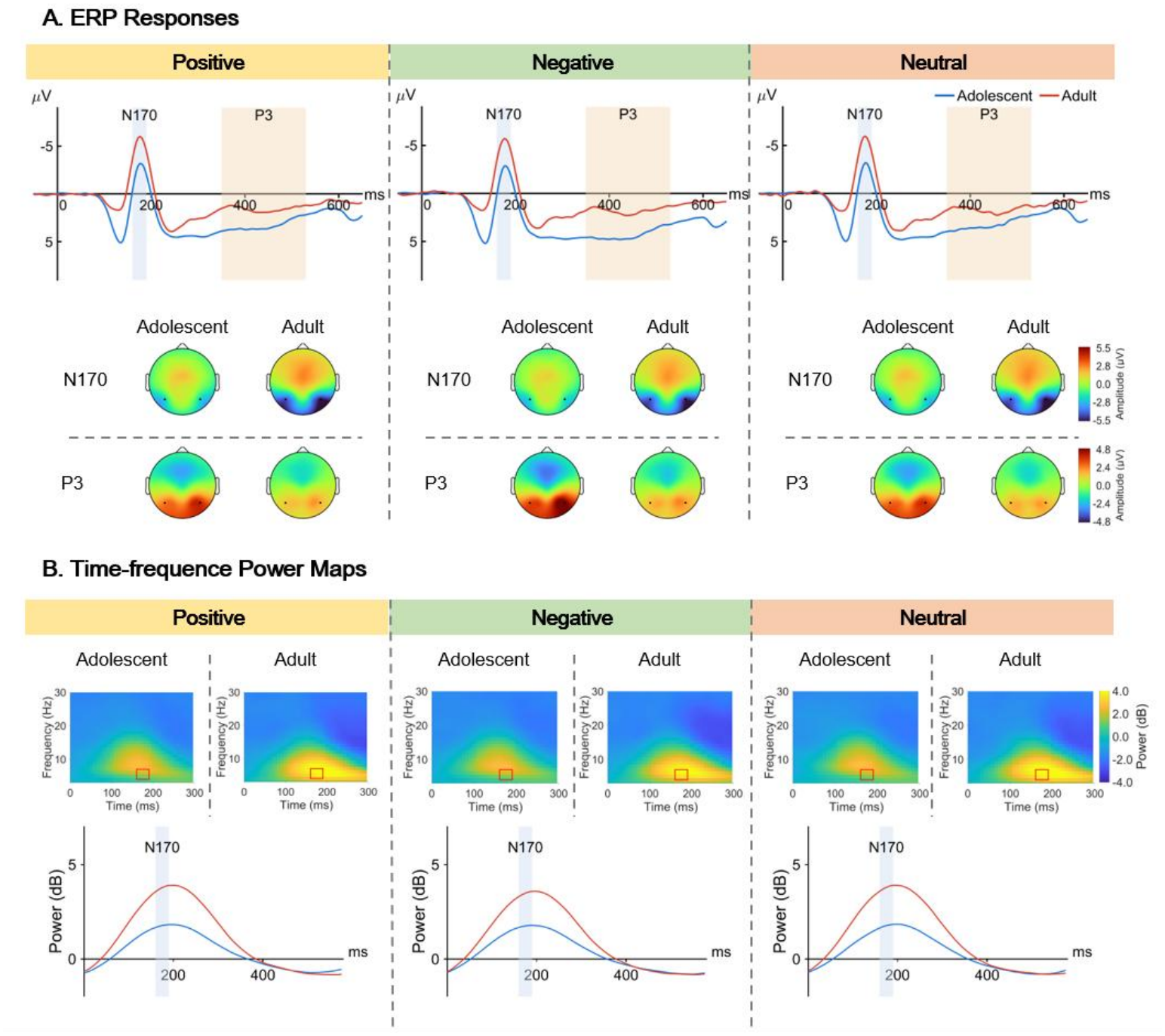
Differences between age groups in ERP responses and time-frequency activity across facial expression conditions. (A) Grand-average ERP waveforms recorded at posterior temporal electrodes P7 and P8 are shown for adolescents and adults. The N170 time window (160-190 ms) is marked by bule shading, whereas the P3 time window (350-530 ms) is marked by orange shading. Scalp maps showed the topographies for the N170 and P3 time windows across conditions. N170 amplitudes were more negative in adults than in adolescents. (B) Time-frequency power maps are shown for adolescents and adults. Red dashed boxes indicate the N170 time window used to analyze theta power (theta: 4-7 Hz). Theta-band time power courses by age group. Adults also showed stronger theta activity in the N170 time window than adolescents, converging with the N170 amplitude findings.

### Sex differences in neural responses vary by age group

**Figure 3** illustrates the significant interaction between age group and sex in N170 amplitude (*F*(1, 146) = 9.25, *p* = .003, *η*_*p*_^*2*^ = .06). Tests of simple effects indicated that adult females showed more negative N170 amplitudes than adult males, *F*(1, 49) = 10.11, *p* = .010, *η*_*p*_^*2*^ = .17. The sex difference was not significant among adolescents, *F*(1, 97) = 0.98, *p* = 1.000, *η*_*p*_^*2*^ = 0.01. N170 peak latency also showed an interaction between age group and sex (*F*(1, 146) = 4.74, *p* = .031, *η*_*p*_^*2*^ = .03). Females (174.52 ± 8.18 ms) had shorter N170 latencies than males (180.07 ± 6.87 ms) overall (*F*(1, 146) = 24.39, *p* < .001, *η*_*p*_^*2*^ = .14). Tests of simple effects showed shorter latencies in adult females (172.38 ± 8.13 ms) than in adult males (181.57 ± 5.43 ms), *F*(1, 49) = 21.44, *p* < .001, *η*_*p*_^*2*^ = .30. No reliable sex difference was observed among adolescents, adolescent females: 175.89 ± 8.00 ms, adolescent males: 179.44 ± 7.35 ms, *F*(1, 97) = 5.31, *p* = .093, *η*_*p*_^*2*^ = .05. Supplementary analyses of frontocentral mean amplitude within the N170 time window also showed a main effect of sex and an interaction between age group and sex. Tests of simple effects showed more positive amplitudes in adult females than in adult males, whereas the sex difference was not significant among adolescents (**Figure S2**).

**Figure 3.**
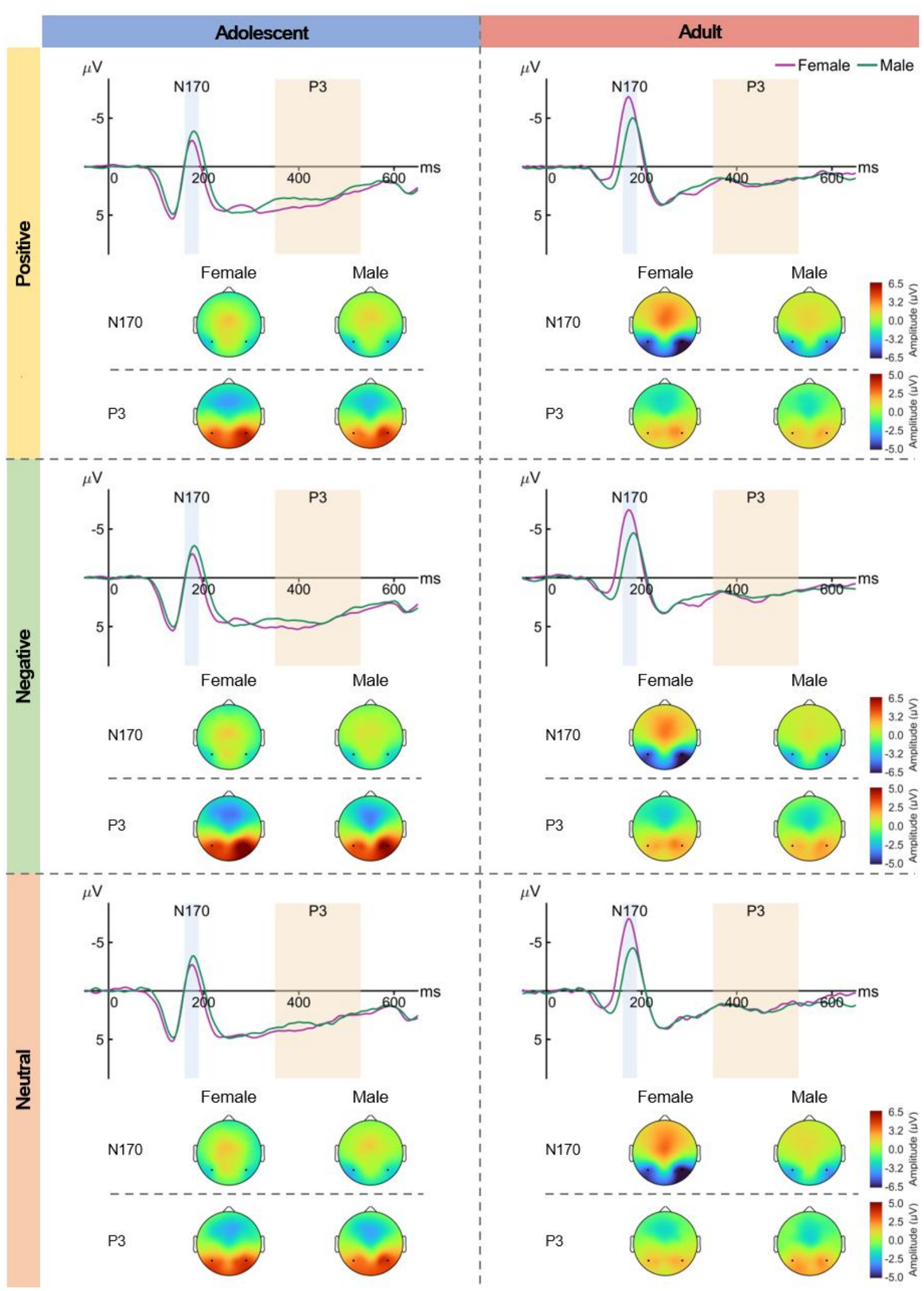
Sex modulation of ERP responses by age group under valence conditions. The N170 amplitudes in adult females showed more negative and earlier N170 responses than in adult males, whereas adolescents showed no significant sex difference. Scalp maps correspond to the N170 and P3 windows.

As shown in **Figure 4**, theta-band power within the N170 time window showed a corresponding interaction between age group and sex (*F*(1, 146) = 15.32, *p* < .001, *η*_*p*_^*2*^ = .09). Females showed greater theta power than males overall (*F*(1, 146) = 5.97, *p* = .016, *η*_*p*_^*2*^ = .04). Tests of simple effects indicated greater theta power in adult females than in adult males (*F*(1, 49) = 10.02, *p* = .011, *η*_*p*_^*2*^ = .17). The sex difference was not significant among adolescents (*F*(1, 97) = 2.17, *p* = .576, *η*_*p*_^*2*^ = .02). Across N170 amplitude, peak latency, and early theta power, sex differences were significant in adults but did not reach significance in adolescents. In supplementary analyses of the P3 window, alpha-band power showed an interaction between sex and valence, with greater power in the neutral condition than in the positive and negative conditions among males but not among females. Beta-band power showed an interaction between age group and sex. Adult males showed lower baseline-relative beta-band power (more negative dB values) than adolescent males, whereas the age-group difference did not reach significance among females after adjustment (**Figure S4**). Exploratory regressions within the adolescent group revealed no significant sex × PDS interaction for either N170 amplitude (β = .60, 95% CI [−1.89, 3.09], p = .634) or theta-band power within the N170 time window (β = −0.62, 95% CI [−1.81, .56], p = .299). Detailed regression results are reported in the Supplementary Results and **Table S4**.

**Figure 4.**
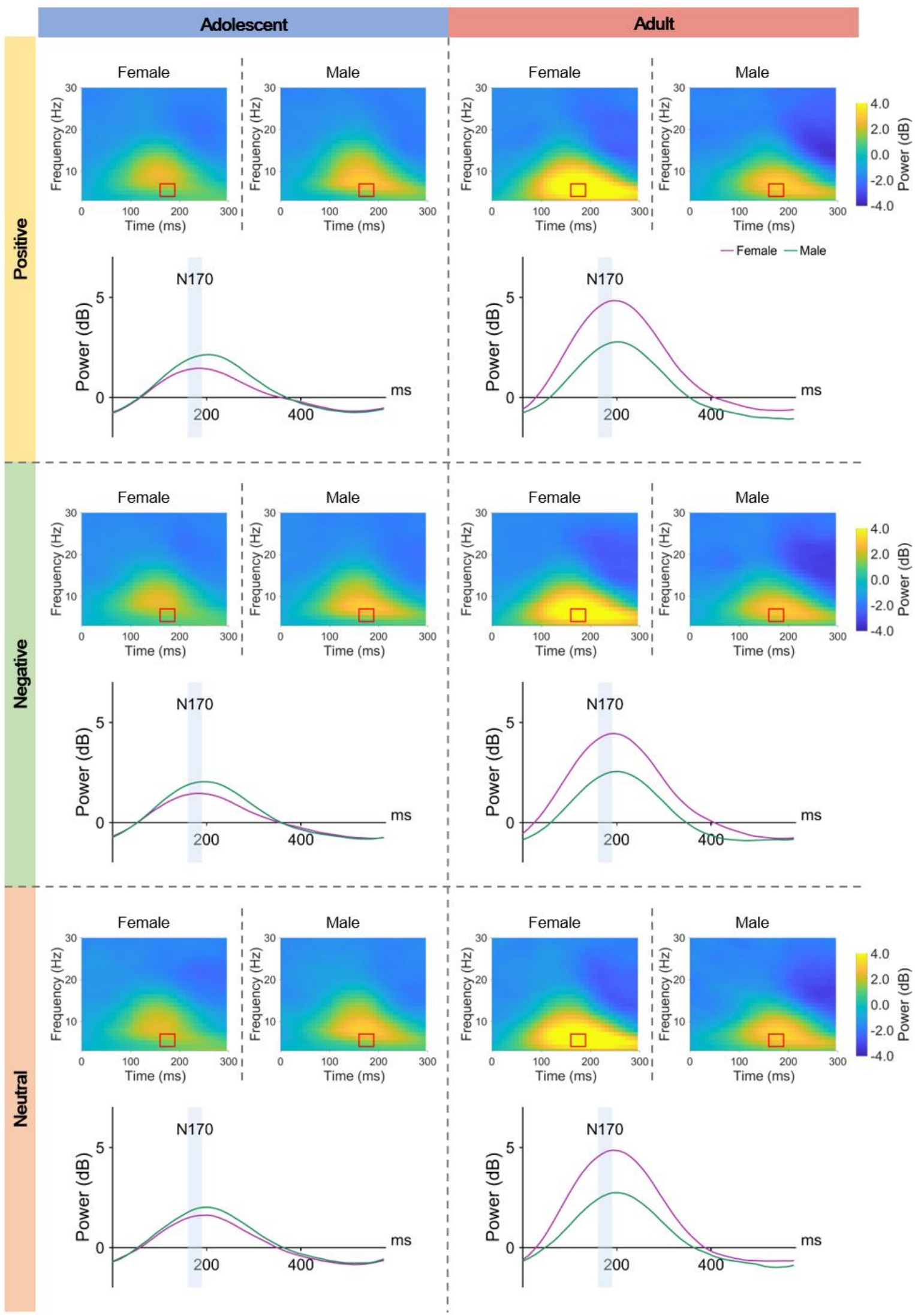
Sex modulation of time–frequency representations across age groups under valence. Red boxes marked the N170 time window used to analyze theta power (theta: 4-7 Hz). Theta-band power time courses are shown by sex. Adult females exhibited greater theta-band activity than adult males, consistent with the significant sex difference observed in N170 amplitude.

## Discussion

In the present study, we examined age- and sex-related differences in early face processing between adolescents and adults. We found that adults showed more negative N170 amplitudes and greater theta power within the N170 time window than adolescents. Adult females also showed more negative N170 amplitudes, shorter latencies, and greater theta power than adult males, while no reliable sex differences were observed in adolescents. Together, these results suggest that both age and sex contribute to variation in early face processing.

The more negative N170 amplitudes in adults are consistent with a previous study that reported a similar age difference in an emotional oddball task in which participants monitored changes in a central fixation cross and ignored the surrounding faces (Liu et al., 2016). This difference may reflect continued specialization of the face processing system and the accumulation of experience with faces. A prior study combining functional MRI and diffusion tensor imaging in participants aged 6–23 years linked age-related differences in the inferior longitudinal fasciculus to an increase in the size of the fusiform face area, providing a possible basis for this interpretation (Scherf et al., 2014). However, a separate ERP study found larger N170 responses to happy and fearful faces in adolescents than in adults (Grose-Fifer et al., 2020), a pattern opposite to our observation. Differences in stimuli and task demands may contribute to the contrasting findings. In our task, participants responded to a probe that followed the faces, and explicit emotion judgments were not required, suggesting the age difference was evident even when facial emotion was not the focus of the task. Supplementary analyses revealed greater posterior positivity in adolescents during the P3 window, which suggests that the age effects differ across the measured ERP components.

Greater theta power in adults adds a frequency-domain perspective to the age difference in early face responses. A previous EEG study reported age-related changes in theta phase synchrony during a Mooney-face perception task (Uhlhaas et al., 2009), and a naturalistic MEG study found lower theta-alpha synchrony in children than adults 120–330 ms after the onset of scenes containing faces (Kozhemiako et al., 2022). The present study extends this literature by comparing adolescents and adults and identifying age and age-by-sex effects in posterior theta power during the N170 window. One possible interpretation is that the theta difference reflects age-related variation in early perceptual and attentional processing of face cues. In a previous dot-probe study, fearful faces enhanced occipitotemporal theta power contralateral to their location, and this modulation covaried with the corresponding N170 modulation (Torrence et al., 2021). A separate adult MEG study found expression-sensitive theta responses within 0–250 ms in visual and parietal regions, among others (Petro et al., 2025). Together, these findings link early theta activity to the perceptual processing and attentional prioritization of faces. However, theta power did not differ significantly across facial expressions in our study. The higher theta power in adults therefore does not necessarily mean that adults were more sensitive to facial emotions. In the P3 window, supplementary analyses revealed no reliable theta effects, whereas adults showed stronger alpha- and beta-band power suppression relative to the prestimulus baseline than adolescents. These findings extend the evidence for age differences to later oscillatory activity, but do not establish that the early theta difference persists into the later window.

The observed sex differences in adults are consistent with a previous ERP study of 293 adults using neutral faces in a familiarity-judgment task, which found earlier and more negative N170 responses in women than in men (Nowparast Rostami et al., 2020). We further showed that this pattern extended to emotional face cues and was accompanied by greater early theta power in adult females. By contrast, adolescents showed no reliable sex differences in N170 amplitude, latency, or early theta power, suggesting that sex differences in early face processing may vary with developmental stage. The exploratory frontocentral analysis also showed a comparable age-by-sex pattern, with more positive amplitudes in adult females than in adult males and no reliable sex difference in adolescents. A possible explanation for developmental variation could be the continued reorganization of face-processing networks. In a cross-sectional fMRI study spanning childhood to adulthood, functional coupling between the right fusiform face area and the opercular portion of the right inferior frontal gyrus during face viewing increased with age in females but decreased in males (Nowling et al., 2024), which may provide indirect support for sex-related differences in face-network development. A separate study reported sex differences in amygdala and orbitofrontal responses during explicit judgments of facial threat in adults but not adolescents (McClure et al., 2004). One possibility is that this developmental pattern may reflect the effects of pubertal hormone exposure on neural systems supporting face processing. For example, Liao et al. (2021) found in 507 young adult men that cumulative testosterone exposure between ages 9 and 17 moderated the associations of current testosterone levels with face-evoked fMRI responses and functional connectivity in young adulthood. However, exploratory analyses in our adolescent sample did not identify a significant sex × PDS interaction for N170 amplitude or early theta power. These analyses therefore did not provide evidence that sex-related differences in these measures varied linearly with self-reported pubertal development. The nonsignificant interactions do not rule out puberty-related influences, and the cross-sectional PDS measure does not directly test the cumulative hormone-exposure account. Although later beta power also showed an age-by-sex interaction, neither within-age-group sex contrast was significant after adjustment, so this result does not establish that the early sex difference persisted into the P3 window.

## Conclusion

In the present study, we compared neural responses during early face processing between adolescents and adults. Adults showed more negative N170 amplitudes and greater early theta power than adolescents. Sex differences in these responses were reliably observed in adults but not in adolescents. Together, these findings suggest that differences in early face processing between adolescents and adults involve both the magnitude of neural responses and the pattern of sex differences.

## Supporting information

Supplementary Results, Figures S1-S5 and Tables S1-S4

## Data and code availability

The data and analysis code supporting the findings of this study are available from the corresponding author upon reasonable request.

## Acknowledgments

Z.C. received support from the National Natural Science Foundation of China (32400925) and the Medical Research Project of Shanghai Xuhui District (SHXH202305/SHXH202504/SHXH202401/SHXHZDXK202308). G.Z. received support from the Key Medical Discipline Program of Shanghai Xuhui District (Grant No. SHXHZDXK202308) and the Key Medical Research Project of Shanghai Xuhui District (Grant No. SHXH202401).

## Author contributions

Guilai Zhan: Writing – original draft, Resources, Funding acquisition. Lingzhi He: Writing – original draft, Visualization, Formal analysis. ChunHua Fei: Writing – original draft, Writing – review & editing. Liangkai Sun: Data curation. Ziru Cui: Data curation. Yi Xu: Writing – review & editing. Jinmei Qin: Writing – review & editing. Zhipeng Cao: Conceptualization, Supervision, Funding acquisition.

## Declaration of generative AI and AI-assisted technologies in the manuscript preparation process

During manuscript preparation, the authors used ChatGPT 6 (OpenAI) to assist with literature searches and improve the clarity of the writing. The authors reviewed and edited the AI-assisted content and take full responsibility for the final manuscript.

