## Supplementary Results, Figures S1-S5 and Tables S1-S4 for "Sex Differences in Early Face Encoding Vary Between Adolescents and Adults"

### Supplementary material

#### Supplementary Results

##### N170-Window Mean Amplitude Over the Frontocentral ROI

Adults showed more positive frontocentral mean amplitudes than adolescents within the N170 time window ($F(1, 148) = 8.84$, $p = .003$, $\eta_p^2 = .06$). Emotional valence also modulated mean amplitude ($F(2, 296) = 4.31$, $p = .017$, $\eta_p^2 = .03$). Compared with the negative condition, both the positive condition ($t(149) = 3.57$, $p = .001$, Cohen’s $d = .29$) and the neutral condition ($t(149) = 2.69$, $p = .024$, Cohen’s $d = .22$) elicited more positive mean amplitudes. Age-group differences in frontocentral ERP responses are shown in **Figure S1**. When participant sex was included in the analysis, females showed more positive mean amplitudes than males ($F(1, 146) = 8.56$, $p = .004$, $\eta_p^2 = .06$). The interaction between age group and sex was significant ($F(1, 146) = 5.04$, $p = .026$, $\eta_p^2 = .03$). Tests of simple effects indicated that adult females showed more positive mean amplitudes than adult males ($F(1, 49) = 14.47$, $p = .002$, $\eta_p^2 = .23$). The sex difference was not significant among adolescents ($F(1, 97) = 0.29$, $p = 1.000$, $\eta_p^2 < .01$). Frontocentral ERP responses by age group and sex are shown in **Figure S2**.

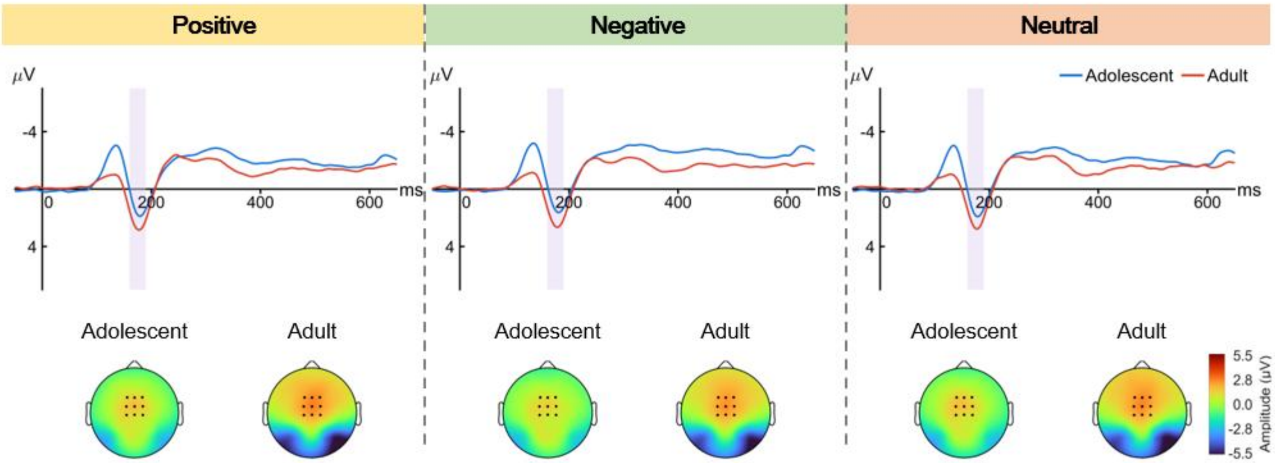


**Figure S1**. Age-group differences in ERP responses to emotional-face valence variable. Grand-average ERP waveform collected over frontocentral region (Fz, F1, F2, FCz, FC1, FC2, Cz, C1, and C2) are displayed for adolescents and adults. The purple shading marked the N170 time window (160-190 ms), whereas scalp maps showed the N170-window topographies across all conditions. N170-window mean amplitudes over the frontocentral region were more positive in adults than in adolescents.

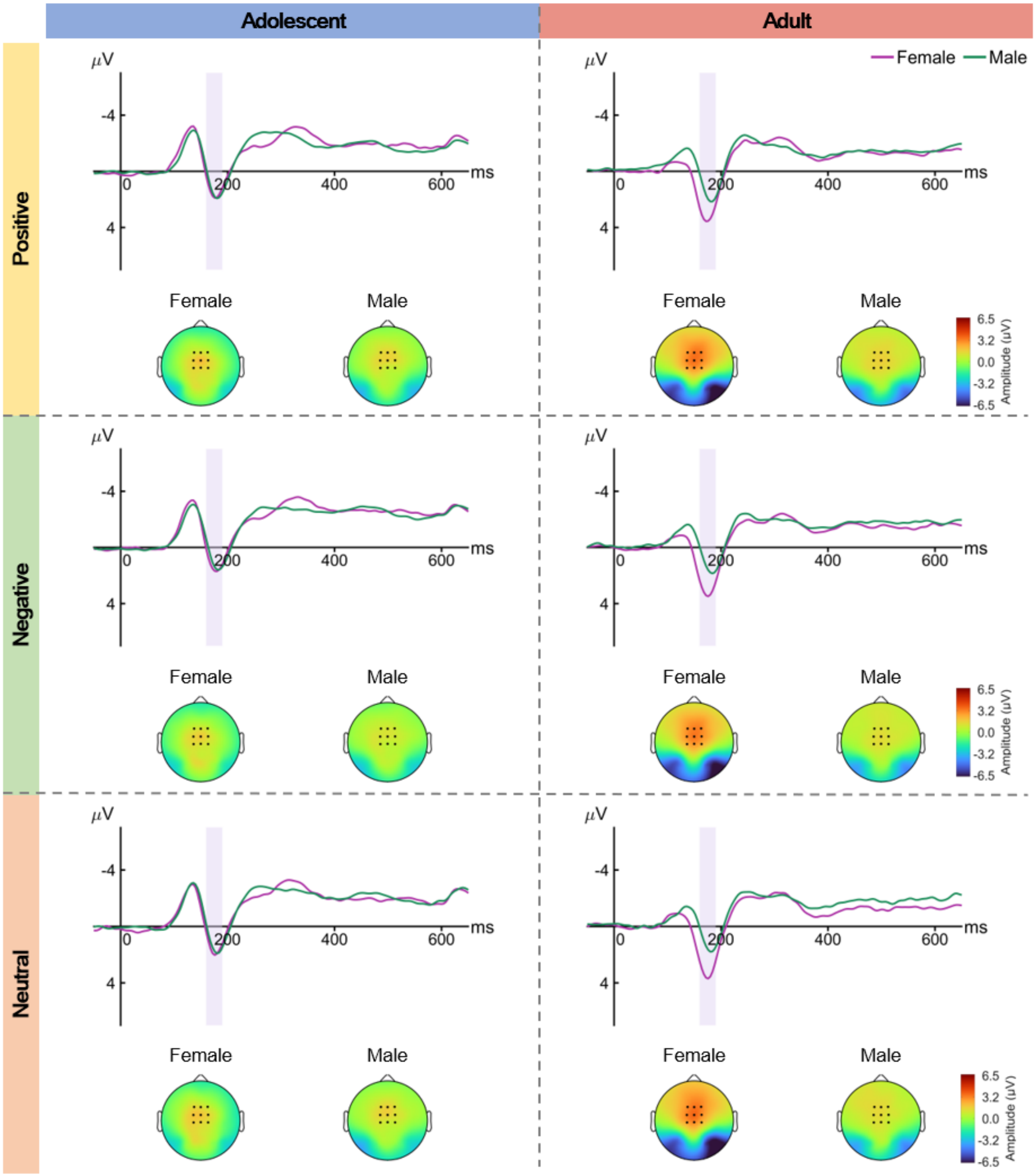



**Figure S2**. Sex modulation of ERP responses by age group under valence conditions. The N170-window frontocentral amplitude in adult females showed more positive than in adult males, whereas adolescents showed no significant sex difference. Scalp maps correspond to the N170 windows.

#### P3-Window Mean Amplitude at P7 and P8

Supplementary analyses of the P3 window at P7 and P8 showed greater posterior positivity in adolescents than in adults ($F(1, 148) = 26.67$, $p < .001$, $\eta_p^2 = .15$). Positivity was greater in the negative condition than in the positive condition ($t(149) = 7.56$, $p < .001$, Cohen’s $d = .62$) and the neutral condition ($t(149) = 5.59$, $p < .001$, Cohen’s $d = 0.46$). The interaction between age group and valence was significant ($F(2, 296) = 8.98$, $p < .001$, $\eta_p^2 = .06$). In adolescents, tests of simple effects showed greater positivity in the negative condition than in the positive condition ($F(1, 98) = 66.58$, $p < .001$, $\eta_p^2 = .40$) and the neutral condition ($F(1, 98) = 38.17$, $p < .001$, $\eta_p^2 = .28$).

#### P3-Window Time-Frequency Analyses

Time–frequency responses in the P3 window are shown by age group in **Figure S3**. No significant effects were observed for theta-band power within the P3 time window (all $p > .05$). Adults showed lower baseline-relative alpha-band power (more negative dB values) than adolescents ($F(1, 148) = 20.66$, $p < .001$, $\eta_p^2 = .12$). Neither the main effect of sex ($F(1, 146) = 2.68$, $p = .104$, $\eta_p^2 = .02$) nor that of emotional valence ($F(2, 296) = 2.82$, $p = .068$, $\eta_p^2 = .02$) was significant in alpha-band power. The interaction between sex and valence was significant ($F(2, 292) = 8.05$, $p < .001$, $\eta_p^2 = .05$). Tests of simple effects indicated that males showed greater alpha-band power in the neutral condition than in the positive condition ($F(1, 77) = 14.02$, $p = .003$, $\eta_p^2 = .15$) and the negative condition ($F(1, 77) = 11.21$, $p = .011$, $\eta_p^2 = .13$). Neither comparison was significant among females ($ps > .05$). Adults showed lower baseline-relative beta-band power (more negative dB values) than adolescents ($F(1, 148) = 26.76$, $p < .001$, $\eta_p^2 = .15$). Emotional valence also modulated beta-band power ($F(2, 296) = 5.71$, $p = .006$, $\eta_p^2 = .04$). Post hoc comparisons showed greater beta-band power in the negative condition than in the neutral condition ($t(149) = 2.78$, $p = .019$, Cohen’s $d = .23$).

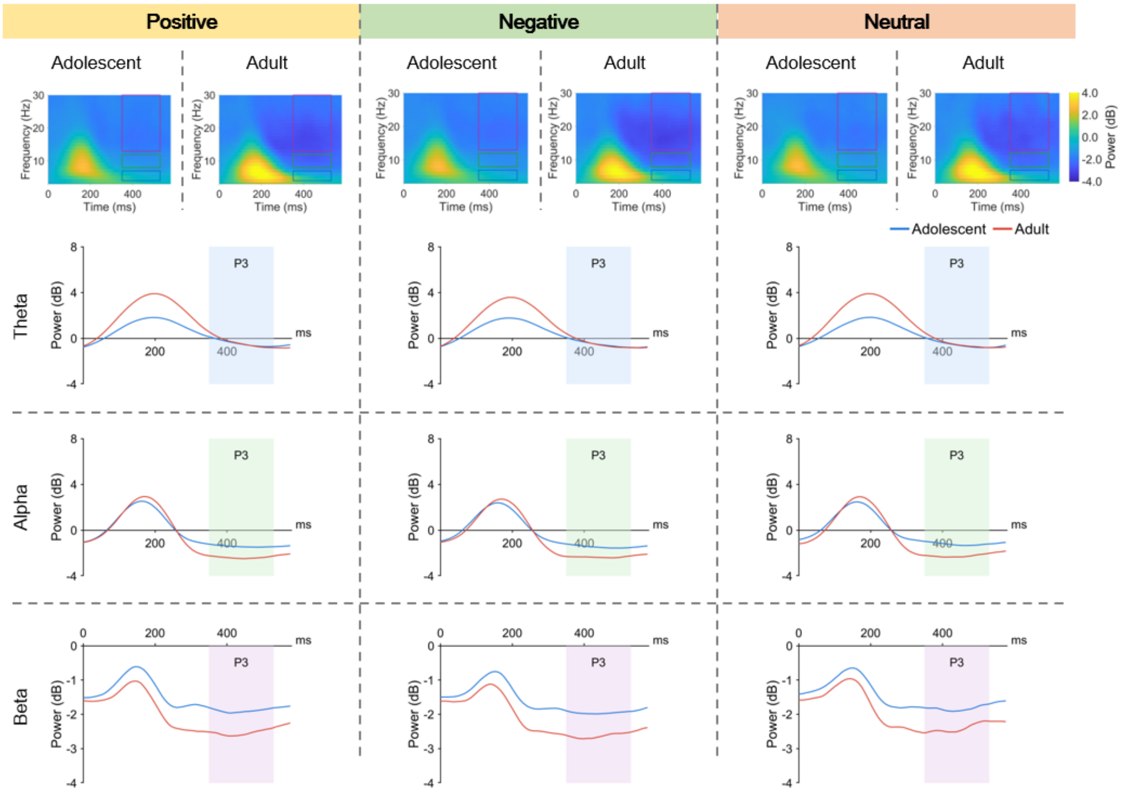


**Figure S3**. Age-related difference in time-frequency activity to emotional-face valence variable. Bule boxes and shading marked the P3-theta analysis window (theta: 4-7 Hz). Green boxes and shading marked the P3-alpha analysis window (alpha: 8-12 Hz). Purple boxes and shading marked the P3-beta analysis window (beta: 13-30 Hz). Adults showed stronger alpha- and beta-band power suppression relative to the prestimulus baseline (more negative dB values) than adolescents.

As shown in **Figure S4**, when participant sex was included in the analysis, females showed greater beta-band power than males ($F(1, 146) = 6.74$, $p = .010$, $\eta_p^2 = .04$). The interaction between age group and sex was significant ($F(1, 146) = 6.62$, $p = .011$, $\eta_p^2 = .04$). Tests of simple effects showed no significant sex difference among adolescents ($F(1, 97) < 0.01$, $p = 1.000$, $\eta_p^2 < .01$) or adults ($F(1, 49) = 5.47$, $p = .094$, $\eta_p^2 = .10$). Comparisons between age groups showed lower baseline-relative beta-band power (more negative dB values) in adult males than in adolescent males ($F(1, 76) = 25.06$, $p < .001$, $\eta_p^2 = .25$). Among females, the age-group difference approached but did not reach statistical significance after adjustment ($F(1, 70) = 6.49$, $p = .052$, $\eta_p^2 = .08$).

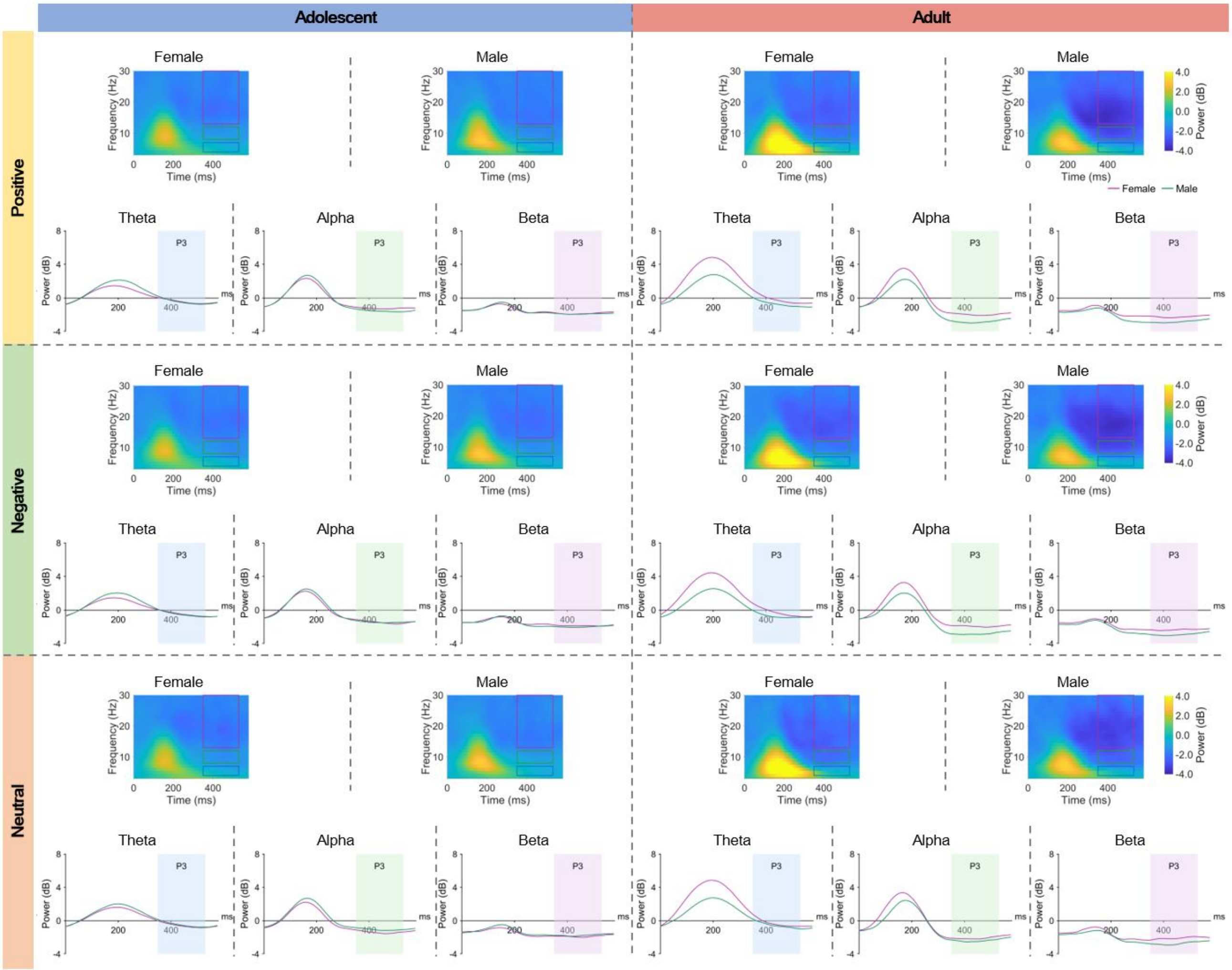


**Figure S4**. Sex modulation of time–frequency representations across age groups under valence. Bule boxes and shading marked the P3-theta analysis window (theta: 4-7 Hz). Green boxes and shading marked the P3-alpha analysis window (alpha: 8-12 Hz). Purple boxes and shading marked the P3-beta analysis window (beta: 13-30 Hz). Beta-band power time courses are shown by sex. Adult males showed stronger beta-band power suppression relative to the prestimulus baseline (more negative dB values) than adolescent males, whereas the difference was not observed in females. And the interaction between age group and sex was insignificant in theta- and alpha-band power.

#### Pubertal Development and Sex Differences in Adolescent Early Face Processing

Exploratory regression analyses were conducted in the 99 adolescents. The analyses included participants with less than 2 missing items that were defined as ‘unclear’ response in five PDS items. Available items were averaged as PDS score (van Rijn et al., 2023). Each regression model finally included 95 adolescents (female: n=43, PDS = $3.14 \pm .50$, age = $14.14 \pm 1.37$; male: n=52, PDS =$2.57 \pm .61$, age = $14.75 \pm 1.94$). The range of PDS was from 1.20 to 4.

For N170 amplitude, the overall model was not significant, $F(4, 90) = 1.12$, $p = .353$, $R^2 = .05$, adjusted $R^2 = .005$. None of the predictor coefficients reached statistical significance (Table S4). The sex × PDS interaction was not significant, $\beta = 0.60$, 95% CI $[-1.89, 3.09]$, $t(90) = 0.48$, $p = .634$.

For theta-band power within the N170 time window, the overall model was not significant, $F(4, 90) = 2.04$, $p = .096$, $R^2 = .08$, adjusted $R^2 = .04$. None of the predictor coefficients reached statistical significance (Table S4). The sex × PDS interaction was not significant, $\beta = -0.62$, 95% CI [−1.81, 0.56], $t(90) = -1.04$, $p = .299$.

Sensitivity models that additionally included the age × sex interaction were also not significant overall for N170 amplitude, $F(5, 89) = .89$, $p = .493$, $R^2 = .05$, adjusted $R^2 = -.006$, or theta-band power, $F(5, 89) = 1.74$, $p = .134$, $R^2 = .09$, adjusted $R^2 = .04$. For amplitude, no significant effects were observed in sex × PDS interaction, $\beta = .70$, 95% CI [−2.30, 3.69], $t(89) = .46$, $p = .645$, or age × sex interaction, $\beta = -0.06$, 95% CI [-1.10, .98], $t(89) = -0.12$, $p = .908$. For theta-band power, the PDS-by-sex interaction was insignificant, $\beta = -0.92$, 95% CI [-2.34, .50], $t(89) = -1.29$, $p = .200$. The sex-by-age interaction was also insignificant, $\beta = .19$, 95% CI [−0.30, 0.68], $t(89) = .76$, $p = .447$. The results may indicate that sex × PDS interaction was not affected by age in both N170 amplitude and theta-band power.

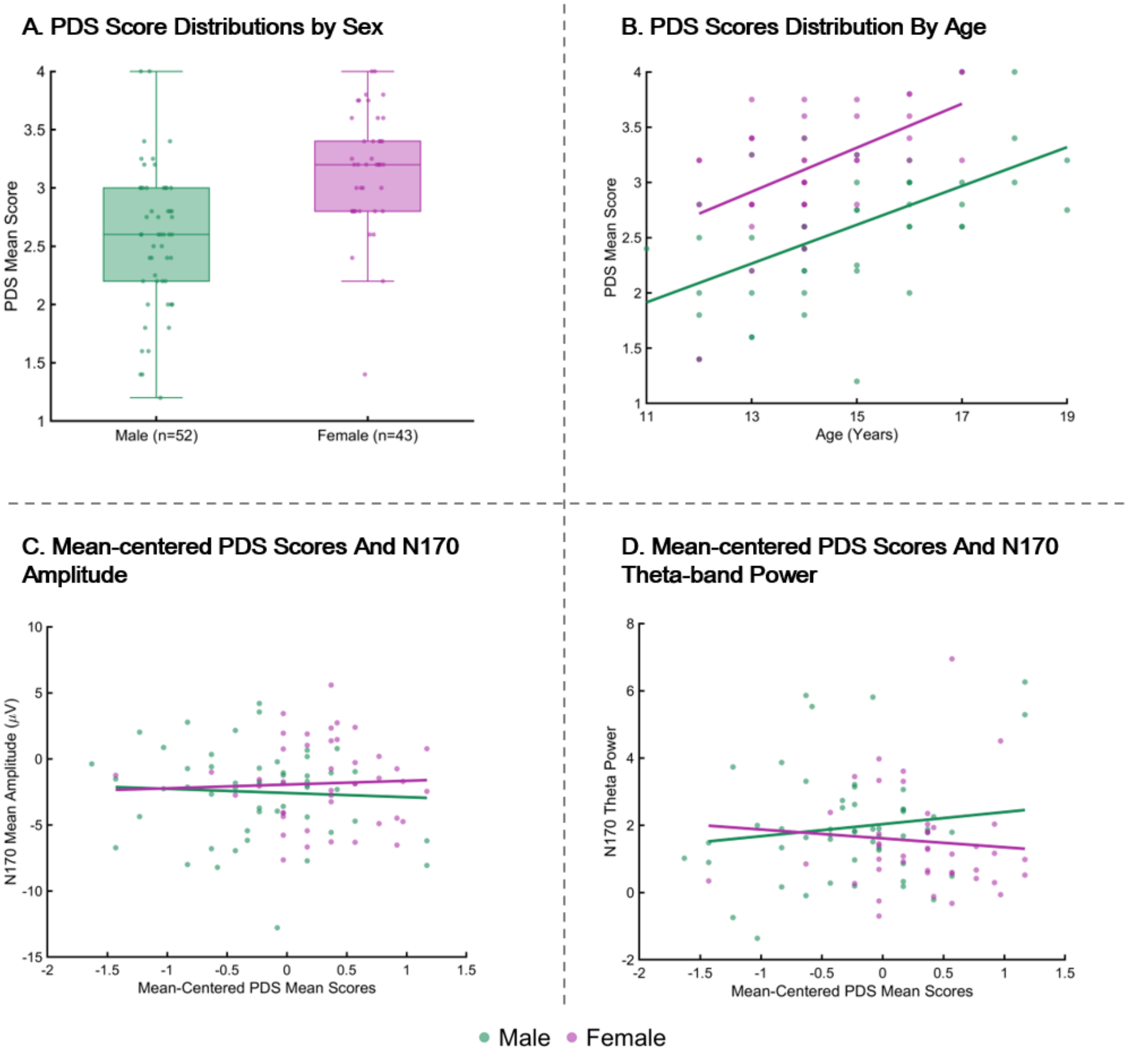

**Figure S5.** Pubertal development and early face-processing responses in adolescents by sex. (A) Distributions of Pubertal Development Scale (PDS) total scores in males (n = 52) and females (n = 43), shown as box plots with individual data points. (B) Associations between age and PDS mean scores by sex. (C, D) Associations of mean-centered PDS mean scores with N170 amplitude (C) and theta-band power (4–7 Hz; D) within the N170 time window (160–190 ms). Points represent individual participants; green denotes males and magenta denotes females. Lines in panels B–D indicate sex-specific linear fits. In age-adjusted regression models, the sex × PDS interaction was not significant for either N170 amplitude ($p = .634$) or theta-band power ($p = .299$; Table S4).

### Supplementary Tables

**Table S1**. Behavioral reaction times and attentional bias scores by age group and sex. Values are mean (SD), ms.

| Measure | Condition | Adolescent female | Adolescent male | Adult female | Adult male |
| --- | --- | --- | --- | --- | --- |
| RT | Positive | 293.45 (28.51) | 304.73 (31.92) | 314.68 (47.35) | 311.88 (39.78) |
| | Negative | 293.85 (26.81) | 304.35 (32.17) | 315.82 (48.66) | 309.92 (40.48) |
| | Neutral/baseline | 296.45 (32.10) | 306.04 (33.18) | 321.86 (55.57) | 313.41 (37.79) |
| | Congruent | 292.26 (26.75) | 304.40 (32.28) | 315.08 (48.18) | 309.16 (38.91) |
| | Incongruent | 295.04 (28.21) | 304.68 (32.19) | 315.42 (47.87) | 312.64 (41.14) |
| AB score | Positive | -1.32 (15.90) | -2.42 (13.05) | -5.38 (14.10) | 2.57 (15.70) |
| | Negative | 6.89 (14.33) | 2.98 (15.98) | 6.08 (13.55) | 4.38 (10.98) |

**Table S2**. Summary of primary neutral effects on N170 amplitude, latency and theta-band power.

| Measure | Model | Effect | DF | F | $p$ | $\eta_p^2$ | $\varepsilon_{GG}$ |
| --- | --- | --- | --- | --- | --- | --- | --- |
| N170 amplitude | Age group x valence | Age group | 1, 148 | 26.78 | < .001 | .15 | |
| | | Valence | 2, 296 | 4.47 | .014 | .03 | .93 |
| | | Age group x valence | 2, 296 | .36 | .686 | .002 | .93 |
| | Age group x sex x valence | Age group | 1, 146 | 26.14 | < .001 | .15 | |
| | | Sex | 1, 146 | 3.46 | .065 | .02 | |
| | | Age group x sex | 1, 146 | 9.25 | .003 | .06 | |
| | | Valence | 2, 292 | 4.31 | .016 | .03 | .93 |
| | | Age group x valence | 2, 292 | .34 | .696 | .002 | .93 |
| | | sex x valence | 2, 292 | .92 | .393 | .006 | .93 |
| | | Age group x sex x valence | 2, 292 | .38 | .667 | .003 | .93 |
| N170 latency | Age group x sex x valence | Age group | 1, 146 | .28 | .595 | .002 | |
| | | Sex | 1, 146 | 24.39 | < .001 | .14 | |
| | | Age group x sex | 1, 146 | 4.74 | .031 | .03 | |
| | | Valence | 2, 292 | 3.41 | .037 | .02 | .95 |
| | | Age group x valence | 2, 292 | 1.32 | .268 | .009 | .95 |
| | | sex x valence | 2, 292 | .17 | .829 | .001 | .95 |
| | | Age group x sex x valence | 2, 292 | .37 | .680 | .003 | .95 |
| N170 theta | | Age group | 1, 148 | 31.81 | < .001 | .18 | |

| | | | | | | | |
|---|---|---|---|---|---|---|---|
| | Age group x valence | Valence | 2, 296 | 2.86 | .062 | .02 | .94 |
| | | Age group x valence | 2, 296 | 2.47 | .090 | .02 | .94 |
| | Age group x sex x valence | Age group | 1, 146 | 32.00 | < .001 | .18 | |
| | | Sex | 1, 146 | 5.97 | .016 | .04 | |
| | | Age group x sex | 1, 146 | 15.32 | < .001 | .09 | |
| | | Valence | 2, 292 | 2.74 | .070 | .02 | .95 |
| | | Age group x valence | 2, 292 | 2.20 | .116 | .01 | .95 |
| | | sex x valence | 2, 292 | .91 | .398 | .006 | .95 |
| | | Age group x sex x valence | 2, 292 | .28 | .741 | .002 | .95 |

Note. The *p* value for effects involving valence were Greenhouse–Geisser corrected when the sphericity assumption is violated.

**Table S3**. Summary of primary neutral effects on P3 amplitude, N170-window frontocentral amplitude and P3-window theta, alpha and beta activity at P7 and P8 electrodes.

| Measure | Measure | Effect | DF | F | $p$ | $\eta_p^2$ | $\varepsilon_{GG}$ |
|---|---|---|---|---|---|---|---|
| P3 amplitude | Age group x valence | Age group | 1, 148 | 26.67 | < .001 | .15 | |
| | | Valence | 2, 296 | 16.03 | < .001 | .10 | .90 |
| | | Age group x valence | 2, 296 | 8.98 | < .001 | .06 | .90 |
| | Age group x sex x valence | Age group | 1, 146 | 26.94 | < .001 | .16 | |
| | | Sex | 1, 146 | .41 | .525 | .002 | |
| | | Age group x sex | 1, 146 | .28 | .596 | .002 | |
| | | Valence | 2, 292 | 15.53 | < .001 | .10 | .90 |
| | | Age group x valence | 2, 292 | 9.10 | < .001 | .06 | .90 |
| | | sex x valence | 2, 292 | .90 | .398 | .01 | .90 |
| | | Age group x sex x valence | 2, 292 | .19 | .807 | .001 | .90 |
| N170-window amplitude over the frontocentral region | Age group x valence | Age group | 1, 148 | 8.84 | .003 | .06 | |
| | | Valence | 2, 296 | 4.31 | .017 | .03 | .93 |
| | | Age group x valence | 2, 296 | .79 | .442 | .01 | .93 |
| | Age group x sex x valence | Age group | 1, 146 | 7.56 | .007 | .05 | |
| | | Sex | 1, 146 | 8.56 | .004 | .06 | |
| | | Age group x sex | 1, 146 | 5.04 | .026 | .03 | |
| | | Valence | 2, 292 | 4.13 | .020 | .03 | .92 |
| | | Age group x valence | 2, 292 | .81 | .439 | .01 | .92 |
| | | sex x valence | 2, 292 | .83 | .429 | .01 | .92 |
| | | Age group x sex x valence | 2, 292 | .28 | .741 | .002 | .92 |
| | | Age group | 1, 148 | .20 | .652 | .001 | |

| | | | | | | | |
|---|---|---|---|---|---|---|---|
| Theta-band power within the P3 time window | Age group x valence | Valence | 2, 296 | .53 | .590 | .004 | .99 |
| | | Age group x valence | 2, 296 | .11 | .890 | .001 | .99 |
| | Age group x sex x valence | Age group | 1, 146 | .09 | .762 | .001 | |
| | | Sex | 1, 146 | 2.27 | .134 | .02 | |
| | | Age group x sex | 1, 146 | 2.31 | .131 | .02 | |
| | | Valence | 2, 292 | .47 | .627 | .003 | .99 |
| | | Age group x valence | 2, 292 | .21 | .808 | .001 | .99 |
| | | sex x valence | 2, 292 | 1.60 | .205 | .01 | .99 |
| | | Age group x sex x valence | 2, 292 | .22 | .798 | .002 | .99 |
| Alpha-band power within the P3 time window | Age group x valence | Age group | 1, 148 | 20.66 | < .001 | .12 | |
| | | Valence | 2, 296 | 2.82 | .068 | .02 | .89 |
| | | Age group x valence | 2, 296 | .37 | .668 | .002 | .89 |
| | Age group x sex x valence | Age group | 1, 146 | 22.22 | < .001 | .13 | |
| | | Sex | 1, 146 | 2.68 | .104 | .02 | |
| | | Age group x sex | 1, 146 | 2.73 | .100 | .02 | |
| | | Valence | 2, 292 | 2.98 | .058 | .02 | .90 |
| | | Age group x valence | 2, 292 | .23 | .775 | .002 | .90 |
| | | sex x valence | 2, 292 | 8.05 | < .001 | .05 | .90 |
| | | Age group x sex x valence | 2, 292 | .63 | .519 | .004 | .90 |
| Beta-band power within the P3 time window | Age group x valence | Age group | 1, 148 | 26.76 | < .001 | .15 | |
| | | Valence | 2, 296 | 5.71 | .006 | .04 | .84 |
| | | Age group x valence | 2, 296 | .47 | .591 | .003 | .84 |
| | Age group x sex x valence | Age group | 1, 146 | 30.69 | < .001 | .17 | |
| | | Sex | 1, 146 | 6.74 | 0.010 | .04 | |
| | | Age group x sex | 1, 146 | 6.62 | 0.011 | .04 | |
| | | Valence | 2, 292 | 5.12 | 0.010 | .03 | .85 |
| | | Age group x valence | 2, 292 | .58 | 0.533 | .004 | .85 |
| | | sex x valence | 2, 292 | 0.51 | 0.571 | .003 | .85 |
| | | Age group x sex x valence | 2, 292 | 1.20 | 0.298 | .01 | .85 |

**Table S4.** Multiple regression analyses of age, sex, PDS, and the sex-by-PDS interaction in relation to N170 amplitude and theta power.

| Measure | Effect | β | SE | 95% CI Lower | 95%CI Upper | DF | *t* | *p* |
|---|---|---|---|---|---|---|---|---|
| N170 amplitude | Mean-centered age | -0.30 | .24 | -0.78 | .17 | 90 | -1.27 | .207 |
| | Sex | .64 | .85 | -1.05 | 2.33 | 90 | .75 | .454 |
| | Mean-centered PDS | -0.32 | .87 | -2.04 | 1.41 | 90 | -0.36 | .716 |
| | Sex × centered PDS | .60 | 1.26 | -1.89 | 3.09 | 90 | .48 | .634 |

| | | | | | | | | |
|---|---|---|---|---|---|---|---|---|
| N170 theta | Mean-centered age | .17 | .11 | -0.06 | .39 | 90 | 1.47 | .145 |
| | Sex | -0.42 | .40 | -1.23 | .38 | 90 | -1.05 | .297 |
| | Mean-centered PDS | .36 | .41 | -0.46 | 1.18 | 90 | .87 | .386 |
| | Sex × centered PDS | -0.62 | .60 | -1.81 | .56 | 90 | -1.04 | .299 |
